# Public COI barcodes place UGC at conserved tryptophan sites across 13 pygmy woodlouse genera: an independent test of Claude Conjecture 89

**DOI:** 10.64898/2026.12.21.775839

**Authors:** Naivedhya Agrawal, Minal Kharat

## Abstract

**Background:** In every genetic code described so far, codons that differ only by a final U or C share one meaning. Claude Conjecture 89 proposes that pygmy woodlouse (Isopoda: Trichoniscidae) mitochondria break this rule, reading UGU as cysteine and UGC as tryptophan, on evidence from assemblies and sequencing reads of 12 species in seven genera. We tested the tryptophan half of the proposal in a different kind of data: public cytochrome c oxidase subunit I (COI) barcodes from taxonomic and biodiversity studies.

**Methods:** We fetched all 278 Trichoniscidae COI records from GenBank and up to 300 records from each of 13 other isopod families, translated them with the invertebrate mitochondrial code and aligned each to *Drosophila melanogaster* COX1. A site counted as a conserved tryptophan when more than half of 246 RefSeq animal COX1 proteins covered it and at least 80% of these carried tryptophan. We counted UGA, UGG, UGC and UGU codons at these sites and elsewhere.

**Results:** In all, 2,804 barcodes passed quality filters, 277 of them from 50 pygmy woodlouse taxa in 18 genera. All 224 pygmy woodlouse UGC codons sat at conserved tryptophan sites, where they made up 17.8% of 1,261 codons; none sat elsewhere. In the other families, none of 12,390 codons at conserved tryptophan sites was UGC, while 63 UGC codons sat at other sites (Fisher exact test, P < 2 × 10^−16^). Away from tryptophan sites, pygmy woodlice used UGU 37 times and UGC never, against 385 and 63 times in the other families (P = 0.009). UGC at tryptophan sites occurred in 154 barcodes from 13 genera, seven of them outside the conjecture’s data, and from 11 of 16 studies. *Trichoniscus pusillus* stood out, with no UGC among 379 tryptophan-site codons in 77 barcodes.

**Conclusions:** Barcodes gathered for taxonomic and biodiversity work reproduce the conjectured placement of UGC at tryptophan sites and extend it to seven genera outside the conjecture’s data. Protein data are needed to show how UGC is read, and *T. pusillus*, whose barcodes carry no UGC, deserves a closer look.

## Introduction

The genetic code is not universal. Many lineages read particular codons differently from the standard code, and the stop codon UGA has been reassigned to tryptophan in multiple lineages [1], among them the mitochondria of invertebrate animals, whose code is NCBI translation table 5 [2]. One rule has held across all of these codes: codons that differ only by a final U or C share their meaning. The tRNA anticodon-codon pairing rules dictate that U- and C-ending codons cannot be given separate meanings, and no known genetic code gives them separate meanings [1].

Claude Conjecture 89 proposes the first exception in an animal [3]. In mitochondrial genes from assemblies and contigs of public sequencing runs of 12 pygmy woodlouse species (Isopoda: Trichoniscidae) in seven genera, UGC occurs 85 times at conserved tryptophan positions and once at a conserved cysteine, whereas 68 UGU codons fall at conserved cysteines and two at tryptophans [3]. Raw long reads from three of the species confirm UGC at conserved tryptophan positions, and in all 12 species the anticodon of the cysteine tRNA has changed from the usual GCA to ACA [3]. This anticodon fits the proposal. In *Escherichia coli*, an engineered tRNA with the anticodon ACA read UGU with 3.6% efficiency, while its reading of UGC stayed below the limit of detection [4].

This evidence comes from genome assemblies and sequencing runs [3]. A real reassignment should leave the same mark in sequences gathered for other purposes. Woodlouse COI barcodes, deposited in GenBank [5] by taxonomic and biodiversity studies, offer such a test. We applied the conjecture’s codon test to all pygmy woodlouse COI barcodes that our GenBank search returned and to barcodes of 13 other isopod families, and asked whether UGC sits at conserved tryptophan sites in pygmy woodlice alone.

## Methods

### Barcode records

On 21 December 2026 we searched the NCBI nucleotide database through E-utilities with the rentrez package, version 1.2.4 [6], in R 4.6.1 [7]. For each family, the query combined the family name as organism, a name of cytochrome c oxidase subunit I in any field (COI, COX1, CO1, cytochrome oxidase subunit 1 or I, or cytochrome c oxidase subunit 1 or I) and a length of 300 to 2,000 bases. We took all 278 Trichoniscidae records and up to 300 records from each of 13 other isopod families (Agnaridae, Armadillidae, Armadillidiidae, Asellidae, Cylisticidae, Ligiidae, Mesoniscidae, Oniscidae, Philosciidae, Platyarthridae, Porcellionidae, Styloniscidae and Trachelipodidae), 2,825 records in all [5].

### Translation and alignment

Each record was translated with the invertebrate mitochondrial code (NCBI table 5), in which UGA codes tryptophan and both UGU and UGC code cysteine [2], on both strands and in all three frames, and the frame with the fewest internal stop codons was kept. Records whose best frame still held an internal stop codon, with fewer than 100 codons, or with less than 50% amino acid identity to the master protein were set aside. The master was the COX1 protein of *Drosophila melanogaster* (RefSeq YP_009047267.1). Each translated barcode was aligned end to end against the master, with free end gaps on the master (match 5, mismatch −2, linear gap penalty 6), and each codon aligned to a master residue took that residue’s position.

### Conserved sites

RefSeq COX1 proteins of 490 to 530 residues, 150 from arthropods and 100 from other animals, were aligned to the master in the same way. Proteins below 45% identity to the master were removed, leaving 246 (150 arthropods and 96 other animals, none from Trichoniscidae). A master position counted as a conserved tryptophan site when at least five references covered it, these made up more than half of the panel, and at least 80% of them carried tryptophan, the rule used in the conjecture [3]. Fourteen positions passed. No cysteine position passed the same rule.

### Codon counts and statistics

Every UGU, UGC, UGA and UGG codon in the aligned barcodes was tabled with its master position, the residues of the reference panel at that position and the class of the site. Counts were compared between pygmy woodlice and the other families with two-sided Fisher exact tests. The UGC share of each genus is given with a 95% Clopper-Pearson interval. The UGC count of *Trichoniscus pusillus* was tested against the share in the rest of the family with a two-sided binomial test, and identity to the master was compared between pygmy woodlouse barcodes with and without UGC with a Wilcoxon rank-sum test. Genera were counted as within the conjecture’s data when the conjecture page named them or when a sequencing run listed there came from them [3]. The page names six of the seven genera of its 12 species and *Protonethes*, which enters one further count; the seventh genus, *Aegonethes*, comes from run ERR14835527, which the European Nucleotide Archive records as *Aegonethes cervinus*. To check the conservation rule, the site calls were repeated with arthropod references only, with non-arthropod references only, and with all references at a 95% cut. The tables, input sequences and scripts are deposited at Zenodo [8].

## Results

### Barcodes

Of the 2,825 records, 2,804 passed the filters: 277 of the 278 Trichoniscidae records, from 50 taxa in 18 genera, and 2,527 records from 158 taxa in 54 genera of the other families (Table 1). The pygmy woodlouse barcodes came from 16 studies, as named in their GenBank records, submitted from 2010 to 2024. Median identity to the master was 0.835 in pygmy woodlice and 0.845 in the other families. Eight of the 14 conserved tryptophan sites were seen in the barcodes, at master positions 4, 23, 79, 101, 124, 184, 234 and 286, and a pygmy woodlouse barcode carried a median of five codons at these sites.

**Table 1.** Barcodes and codons in pygmy woodlice and in 13 other isopod families.

| **Characteristic** | **Pygmy woodlice (Trichoniscidae)** | **13 other isopod families** |
|---|---|---|
| Barcodes | 277 | 2,527 |
| Taxa | 50 | 158 |
| Genera | 18 | 54 |
| Identity to *D. melanogaster* COX1, median (IQR) | 0.835 (0.817-0.844) | 0.845 (0.831-0.860) |
| Tryptophan-site codons per barcode, median (range) | 5 (3-6) | 5 (2-7) |
| Codons at conserved tryptophan sites, n (%) |  |  |
| UGA | 603 (47.8) | 7,523 (60.7) |
| UGG | 434 (34.4) | 4,865 (39.3) |
| UGC | 224 (17.8) | 0 |
| UGU | 0 | 2 (0.02) |
| All | 1,261 | 12,390 |
| Codons at other sites, n |  |  |
| UGC | 0 | 63 |
| UGU | 37 | 385 |

### UGC sits at conserved tryptophan sites only in pygmy woodlice

At the conserved tryptophan sites, pygmy woodlice used UGA 603 times (47.8%), UGG 434 times (34.4%) and UGC 224 times (17.8%), and never UGU (Table 1; Figure 1a). The other families used UGA 7,523 times (60.7%), UGG 4,865 times (39.3%), UGU twice and UGC never among their 12,390 codons at these sites (P < 2 × 10^−16^ for UGC against the other codons). The placement held in both directions. All 224 pygmy woodlouse UGC codons sat at conserved tryptophan sites and none at any other site, whereas all 63 UGC codons of the other families sat at other sites (P < 2 × 10^−16^). None of these 63 sat at a site where the commonest reference residue was cysteine; they came from eight families, 32 of them from Ligiidae.

**Figure 1.**
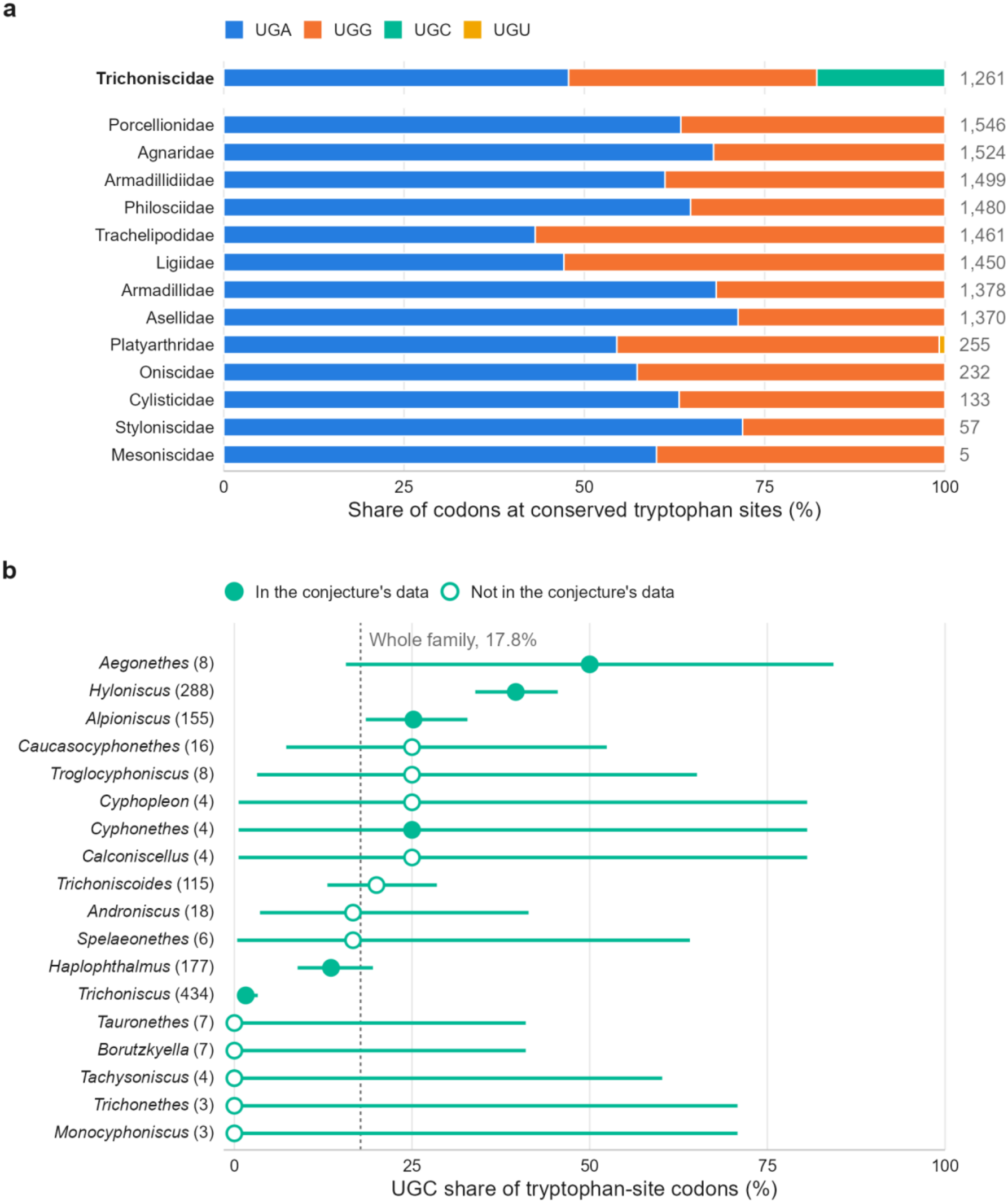
Codons at conserved tryptophan sites in COI barcodes. (a) Shares of UGA, UGG, UGC and UGU among the codons at the eight conserved tryptophan sites seen in the barcodes, for pygmy woodlice (Trichoniscidae) and 13 other isopod families; numbers at the right give the codons counted. (b) UGC share of the tryptophan-site codons of each pygmy woodlouse genus with its 95% Clopper-Pearson interval. Filled circles mark genera in the conjecture’s data [3] and open circles genera outside it; numbers after the names give the codons counted, and the dashed line marks the share for the whole family (17.8%).

### UGU stays away from tryptophan sites

Away from tryptophan sites, pygmy woodlice used UGU 37 times and UGC never, while the other families used UGU 385 times and UGC 63 times (P = 0.009). At 25 of the 37 pygmy woodlouse UGU codons the commonest reference residue was alanine, and 23 of the 37 came from the 23 barcodes of *Trichoniscoides helveticus*. Because no cysteine site passed the conservation rule, UGU could be compared only at variable sites.

### Sites and barcodes

UGC appeared at five of the eight sites (Table 2). It was commonest at position 79, where 102 pygmy woodlouse barcodes from seven genera carried it, and at position 101 (69 barcodes, five genera). The three sites without UGC (positions 4, 234 and 286) held only five pygmy woodlouse codons between them. Of the 154 barcodes with UGC, 85 carried one UGC, 68 carried two and one carried three.

**Table 2.** Codons at the eight conserved tryptophan sites seen in the barcodes. Positions are those of *Drosophila melanogaster* COX1, and the reference share is the percentage of covering reference proteins with tryptophan. No UGC occurred at these sites in the other families.

|  |  | **Pygmy woodlice** |  |  |  | **13 other families** |  |  |
| **Position** | **Reference share (%)** | **UGA** | **UGG** | **UGC** | **Genera with UGC** | **UGA** | **UGG** | **UGU** |
|---|---|---|---|---|---|---|---|---|
| 4 | 100.0 | 0 | 0 | 0 | 0 | 9 | 0 | 0 |
| 23 | 97.6 | 144 | 61 | 3 | 2 | 1,401 | 737 | 0 |
| 79 | 97.6 | 129 | 28 | 102 | 7 | 1,548 | 861 | 1 |
| 101 | 100.0 | 105 | 100 | 69 | 5 | 1,753 | 755 | 1 |
| 124 | 100.0 | 168 | 75 | 32 | 6 | 1,258 | 1,265 | 0 |
| 184 | 99.6 | 52 | 170 | 18 | 3 | 1,254 | 1,218 | 0 |
| 234 | 100.0 | 5 | 0 | 0 | 0 | 296 | 29 | 0 |
| 286 | 100.0 | 0 | 0 | 0 | 0 | 4 | 0 | 0 |

### Genera and species

UGC at tryptophan sites appeared in 13 of the 18 genera (Figure 1b) and in 36 taxa, 32 of them named species. Six of the 13 genera belong to the conjecture’s data (*Aegonethes, Alpioniscus, Cyphonethes, Haplophthalmus, Hyloniscus* and *Trichoniscus*), and the other seven (*Androniscus, Calconiscellus, Caucasocyphonethes, Cyphopleon, Spelaeonethes, Trichoniscoides* and *Troglocyphoniscus*) lie outside it. The five genera without UGC carried only three to seven tryptophan-site codons each. Barcodes with UGC came from 11 of the 16 studies and from Canada, Germany, Italy, Japan and Luxembourg.

Of the 15 species with at least ten tryptophan-site codons, 11 carried UGC (Table 3). *Hyloniscus riparius* carried the most, 112 of 284 codons (39.4%). *Trichoniscus pusillus*, the best sampled species with 77 barcodes, carried none of 379, against 224 of 882 (25.4%) in the rest of the family; about 96 would be expected at that share (binomial test, P < 2 × 10^−16^). It carried no UGC away from tryptophan sites either. Its congener *T. aphonicus* also carried none (0 of 23), whereas *T. lindbergi* carried 4 of 10.

**Table 3.** Pygmy woodlouse species with at least ten tryptophan-site codons, grouped by genus.

| **Species** | **Barcodes** | **Tryptophan-site codons** | **UGC, n (%)** | **UGU at other sites** |
|---|---|---|---|---|
| *Alpioniscus* |  |  |  |  |
| *absoloni* | 3 | 10 | 4 (40.0) | 0 |
| *balthasari* | 4 | 15 | 1 (6.7) | 0 |
| *heroldi* | 5 | 20 | 8 (40.0) | 0 |
| *iapodicus* | 3 | 11 | 0 | 0 |
| *strasseri* | 8 | 30 | 7 (23.3) | 0 |
| *velebiticus* | 3 | 12 | 4 (33.3) | 0 |
| *Androniscus* |  |  |  |  |
| *roseus* | 2 | 10 | 0 | 0 |
| *Haplophthalmus* |  |  |  |  |
| *danicus* | 19 | 95 | 19 (20.0) | 0 |
| *mengii* | 3 | 15 | 3 (20.0) | 0 |
| *montivagus* | 12 | 59 | 1 (1.7) | 0 |
| *Hyloniscus* |  |  |  |  |
| *riparius* | 57 | 284 | 112 (39.4) | 0 |
| *Trichoniscoides* |  |  |  |  |
| *helveticus* | 23 | 115 | 23 (20.0) | 23 |
| *Trichoniscus* |  |  |  |  |
| *aphonicus* | 7 | 23 | 0 | 2 |
| *lindbergi* | 3 | 10 | 4 (40.0) | 0 |
| *pusillus* | 77 | 379 | 0 | 5 |

### Robustness

The result did not depend on the reference panel. With arthropod references only (150 proteins, 14 conserved tryptophan sites), with non-arthropod references only (96 proteins, 16 sites), or with all 246 references at a 95% cut (13 sites), pygmy woodlice still carried 224 UGC codons at tryptophan sites and none elsewhere, and the other families carried none at tryptophan sites. Pygmy woodlouse barcodes with UGC aligned slightly less closely to the master than those without (median identity 0.829 against 0.851; Wilcoxon P = 3.1 × 10^−12^). Because the invertebrate mitochondrial code reads UGC as cysteine, each UGC at a tryptophan site counts as a mismatch, which lowers the identity of these barcodes.

## Discussion

Barcodes gathered for taxonomic and biodiversity work, a different kind of data from the assemblies and reads behind the conjecture’s counts, reproduce its central observation [3]: in pygmy woodlouse mitochondria, UGC sits where other animals keep tryptophan. The placement is strict. Every pygmy woodlouse UGC sat at a conserved tryptophan site, UGC made up nearly a fifth of the codons at those sites, and in 13 other isopod families UGC never appeared at such a site.

Other explanations predict other patterns. Sequencing errors or nuclear copies of mitochondrial DNA would scatter UGC across sites rather than confine it to conserved tryptophan sites, and would be expected in the other families as well. A true change from tryptophan to cysteine at these sites would be expected to bring UGU as well as UGC, since pygmy woodlice used UGU, never UGC, at their other sites (37 to none), yet no UGU sat at any of their tryptophan sites. A single faulty source is also unlikely, because UGC came from 11 studies with nine different first authors, from 13 genera and from five countries.

The pattern fits the mechanism the conjecture proposes [3]. With A in place of G at the wobble position, the cysteine tRNA would read UGU but not UGC, as the engineered ACA tRNA does in *E. coli* [4], leaving UGC open to a tryptophan reader. Shulgina and Eddy noted that U- and C-ending codons have not been given separate meanings in any known genetic code [1]; if protein evidence confirms the reading, pygmy woodlouse mitochondria would be the first case.

*Trichoniscus pusillus* stands apart. Across 77 barcodes it never used UGC, at tryptophan sites or elsewhere, although the conjecture reports cysteine tRNA transcripts with the ACA anticodon in this species [3]. In the codon capture model of reassignment, a codon is first driven to very low usage and only later takes a new meaning [1]. *T. pusillus* may hold UGC in that unused state, or its lineage may avoid UGC for another reason. Its congener *T. aphonicus* also lacked UGC (0 of 23), whereas *T. lindbergi* carried it. Long reads, RNA reads and protein data from these *Trichoniscus* species could separate these possibilities.

The barcodes also widen the range of the observation. Six of the eight genera in the conjecture’s data were represented, and all six carried UGC at tryptophan sites; so did seven genera outside that data.

This study has limits. Codon counts are not protein: like the conjecture, the barcodes cannot show which amino acid is made at UGC, or whether UGC is read as both tryptophan and cysteine. No cysteine site of COX1 is conserved at 80% across the reference panel, so the cysteine half of the conjecture rests here on variable sites only. Codons within a species, and species within the family, are not independent, while the tests treat codons as independent; 23 of the 37 UGU codons away from tryptophan sites came from one species. Species names are as deposited, and 70 of the 277 pygmy woodlouse records give no country. The five genera without UGC carried too few codons to judge. Finally, the barcodes cannot tell whether the two UGU codons at tryptophan sites in Platyarthridae are sequencing errors or real substitutions.

## Conclusions

Public COI barcodes, gathered for taxonomic and biodiversity work, place UGC at conserved tryptophan sites in 13 pygmy woodlouse genera and at no other site, and never at such sites in 13 other isopod families. They support the observation behind Claude Conjecture 89 and single out *Trichoniscus pusillus*, whose barcodes carry no UGC.

## Data availability

The barcode table with the GenBank accessions of all 2,804 barcodes, the codon table, the counts by family, genus and species, the source list, the input sequence files and the two analysis scripts that rebuild every table are deposited at Zenodo under a CC BY 4.0 licence (https://doi.org/10.5281/zenodo.25470558) [8].

## Acknowledgements

We thank the authors of the 16 studies behind the pygmy woodlouse barcodes (Table 4) and of the barcodes of the other families, whose accessions are listed in the deposit [8].

**Table 4.** Studies behind the pygmy woodlouse barcodes, as named in their GenBank records.

| **First author** | **Study** | **Barcodes** | **With UGC** |
|---|---|---|---|
| Published |  |  |  |
| Bedek | Molecular and taxonomic analyses in troglobiotic *Alpioniscus* (*Illyrionethes*) species from the Dinaric Karst (Isopoda: Trichoniscidae). Zool J Linn Soc 187 (3), 539-584 (2019) | 35 | 26 |
| Dimitriou | An all-inclusive approach: A universal protocol for the successful amplification of four genetic loci of all Onscidea. MethodsX 9, 101762 (2022) | 35 | 16 |
| deWaard | A reference library for Canadian invertebrates with 1.5 million barcodes, voucher specimens, and DNA samples. Sci Data 6 (1), 308 (2019) | 26 | 14 |
| Telfer | Biodiversity inventories in high gear: DNA barcoding facilitates a rapid biotic survey of a temperate nature reserve. Biodivers Data J 3, E6313 (2015) | 6 | 1 |
| Unpublished |  |  |  |
| Raupach | High molecular divergence of the DNA barcode fragment within Central European woodlice species (Crustacea: Isopoda: Oniscidea) | 65 | 41 |
| deWaard | BIOUG Archive GGBN Data Release | 61 | 30 |
| Raupach | Surprisingly high molecular divergence of the DNA barcode fragment within Central European woodlice species (Crustacea: Isopoda: Oniscidea) | 26 | 14 |
| Taiti | The genus *Alpioniscus* Racovitza, 1908 (Isopoda, Oniscidea, Trichoniscidae) in Sardinia: taxonomy and natural history | 9 | 7 |
| Jeffery | Crustacean DNA Barcoding | 3 | 0 |
| Karasawa | An exotic species *Porcellio dilatatus* Brandt, 1833 collected from the Takizawa Cave, and terrestrial isopods at the surrounding area | 2 | 2 |
| Dainelli | Macroinvertebrate diversity patterns in a guano-rich temperate cave | 2 | 2 |
| Stormer | Distribution and diversity of terrestrial isopods (Isopoda: Oniscidea) in Canada, with new records from Alberta | 2 | 1 |
| Not given | iBOL Data Release | 2 | 0 |
| Barbuto | A DNA barcoding approach for the identification of Oniscidea isopods | 1 | 0 |
| Harrison | Arthropod diversity in shallow subterranean habitats of the Appalachian Mountains | 1 | 0 |
| Caterino | Shedding light on dark taxa in high Appalachian leaf litter - assessing patterns of endemicity using large scale, voucher-based barcoding. Insect Conservation and Diversity, in review | 1 | 0 |

## Author contributions

Naivedhya Agrawal: methodology, validation, and review and editing. Minal Kharat: conceptualisation, data curation, formal analysis and writing of the original draft. Both authors approved the final manuscript.

